# The emergence of procollagen-specific molecular chaperone HSP47 during animal evolution

**DOI:** 10.64898/2026.12.10.773164

**Authors:** Hibi Inoue, Kazunori K. Fujii, Akiko Hozumi, Yasunori Sasakura, Takaki Koide

## Abstract

Heat-shock protein 47 (HSP47), encoded by SERPINH1, is an endoplasmic reticulum (ER)-resident procollagen-specific molecular chaperone belonging to the serine protease inhibitor (serpin) superfamily. It plays an essential role in collagen biosynthesis in mammals by stabilizing triple-helical folding intermediates of procollagen otherwise unstable at the body temperature. Although collagens are extracellular matrix proteins widely distributed across Metazoa, the evolutionary origin of HSP47 is still debated. In this study, we investigated the evolutionary origin of HSP47 by examining the collagen-binding abilities of HSP47-like proteins from various animals. We show that HSP47 may also be involved in collagen biosynthesis in tunicates, an invertebrate chordate lineage. A *Ciona* serpin predicted by sequence analysis to localize to the ER lumen bound to collagen with sequence specificity similar to that of mammalian HSP47. Furthermore, knockdown of the putative ER-resident serpin in *Ciona* embryos markedly increased the incidence of morphological abnormalities in the collagen-rich notochord. In contrast, no detectable collagen binding was observed for putative ER-resident serpins from non-tunicate invertebrates, and some of them showed inhibitory activity against a serine protease, unlike mammalian HSP47. These results suggest that the mechanism by which HSP47 stabilizes collagen may have been acquired in the most recent common ancestor of tunicates and vertebrates. This finding supports the notion that HSP47 was acquired prior to the functional expansion of collagen in vertebrates and the evolution of high body temperatures in homeotherms.

## Introduction

Collagens are extracellular matrix proteins found in all multicellular animals. In vertebrates, they maintain tissue structure and regulate various biological functions through interactions with other macromolecules including membrane receptors and matricellular proteins. During the biosynthesis of fibrillar collagens, three procollagen α chains containing Gly-Xaa-Yaa repeats assemble into a triple helix in the endoplasmic reticulum (ER) lumen from the C-terminus toward the N-terminus after trimerizing at the C-propeptides [1] (Engel J and Prockop DJ, 1991). The procollagen-specific molecular chaperone heat-shock protein 47 (HSP47; serpin H1) specifically binds to triple-helical regions of procollagen [2, 3] (Koide T *et al*., 2000; Tasab M *et al*., 2000). HSP47 is an ER-resident protein belonging to the serine protease inhibitor (serpin) superfamily [4, 5] (Nagata K *et al*., 1986; Hirayoshi K *et al*., 1991). Two major functions have been proposed for HSP47: thermal stabilization of procollagen triple helices [6] (Fujii KK *et al*., 2019) and inhibition of lateral aggregation of procollagen molecules [7, 8] (Thomson CA and Ananthanarayanan VS, 2000; Ishida Y *et al*., 2006).

HSP47 is essential in mammals. Mice lacking HSP47 by disrupting both alleles of the gene exhibited defective collagen folding and died during embryonic development [9, 10] (Nagai N *et al*., 2000; Ishida Y *et al*., 2011). In human and dachshund, missense mutations in the HSP47 gene caused osteogenesis imperfecta associated with abnormal collagen secretion and/or posttranslational overmodification [11–14] (Drögemüller C *et al*., 2009; Christiansen HE *et al*., 2010; Lindert U *et al*., 2015; Syx D *et al*., 2021). These findings underscore the importance of HSP47 for proper collagen biosynthesis in mammals.

However, it remains unclear whether HSP47 assists collagen biosynthesis in all collagen-producing animals. Biochemical studies of HSP47 have focused on proteins from endothermic homeotherms, such as mammals and birds. Putative orthologs of human HSP47 have also been identified in other vertebrates. A single HSP47 gene has been reported in most tetrapods, lobe-finned fish, and cyclostomes, whereas ray-finned fishes typically have two or three paralogs [15, 16] (Nagai N *et al*., 1999; Kumar A *et al*., 2017).

There is no consensus on whether invertebrates possess HSP47. Serpins are distributed across the kingdoms of life [17, 18] (Potempa J *et al*., 1994; Spence MA *et al*., 2021), and 36 genes encoding functional serpins have been identified in humans [19] (Law RH *et al*., 2006). Invertebrate serpins have been classified separately from vertebrate serpins [20–22] (Kumar A, 2015; Kumar A *et al*., 2014; Ragg H *et al*., 2009). The evolutionary relationships between vertebrate and invertebrate serpins remain poorly resolved. Even in tunicates, the closest living invertebrate relatives of vertebrates, a study of two *Ciona* species identified no clear orthologs of vertebrate serpins [21] (Kumar A *et al*., 2014). However, HSP47-like proteins have been reported in more distantly related invertebrates, including the arthropod *Drosophila melanogaster* [23] (Sepulveda D *et al*., 2018) and the cnidarian *Leptogorgia virgulata* [24] (Kingsley RJ *et al*., 2003). Most previous studies of HSP47 evolution have relied on sequence analysis. Although serpins share a highly conserved three-dimensional structure, their amino acid sequences can be highly divergent. This makes it difficult to infer serpin functions and identify orthologs.

Here, we functionally characterized invertebrate HSP47 candidates selected by sequence analysis. We detected collagen binding by vertebrate HSP47s and a predicted ER-resident serpin from the tunicate *Ciona intestinalis*. In contrast, no detectable collagen binding was observed for the tested candidates from non-tunicate invertebrates, and some of these proteins exhibited protease inhibitory activity. Sequence analysis also predicted that most invertebrate HSP47 candidates are inhibitory serpins. Taken together, these findings support the hypothesis that HSP47 arose in the common ancestor of tunicates and vertebrates. Based on the results, we discuss the evolutionary significance of acquiring a procollagen-specific molecular chaperone.

## Results

### Sequence features of putative ER-resident serpins in invertebrates

During intracellular procollagen transport, HSP47 dissociates from procollagen and is retrieved to the ER *via* an ER retrieval signal [25] (Satoh M *et al*., 1996). All vertebrate HSP47s possess a C-terminal [RKH]DEL-type ER retrieval signal [16] (Kumar A *et al*., 2017), which is found only in HSP47 among the mammalian serpins catalogued in a previous study [26] (Heit C *et al*., 2013). We therefore investigated whether putative ER-resident serpins in invertebrates might function as HSP47. Using BLAST searches, we collected invertebrate serpin sequences with a C-terminal ER retrieval signal matching [KRHQSA]-[DENQ]-E-L [27, 28] (Hulo N *et al*., 2006; Raykhel I *et al*., 2007). We then selected sequences of 350–500 amino acids with a predicted N-terminal signal peptide, yielding a set of 330 candidate invertebrate HSP47 genes. This dataset included serpins from a broad range of invertebrate taxa, from tunicates to cnidarians (Table 1). As indicated in the uppermost column, five putative ER-resident serpin genes were identified in three ascidian species, four of which encode non-inhibitory serpins. Serpin 28F from *Drosophila melanogaster*, previously reported as an HSP47 homolog [23] (Sepulveda D *et al*., 2018), was not included because it lacks an ER retrieval signal.

**Table 1.**
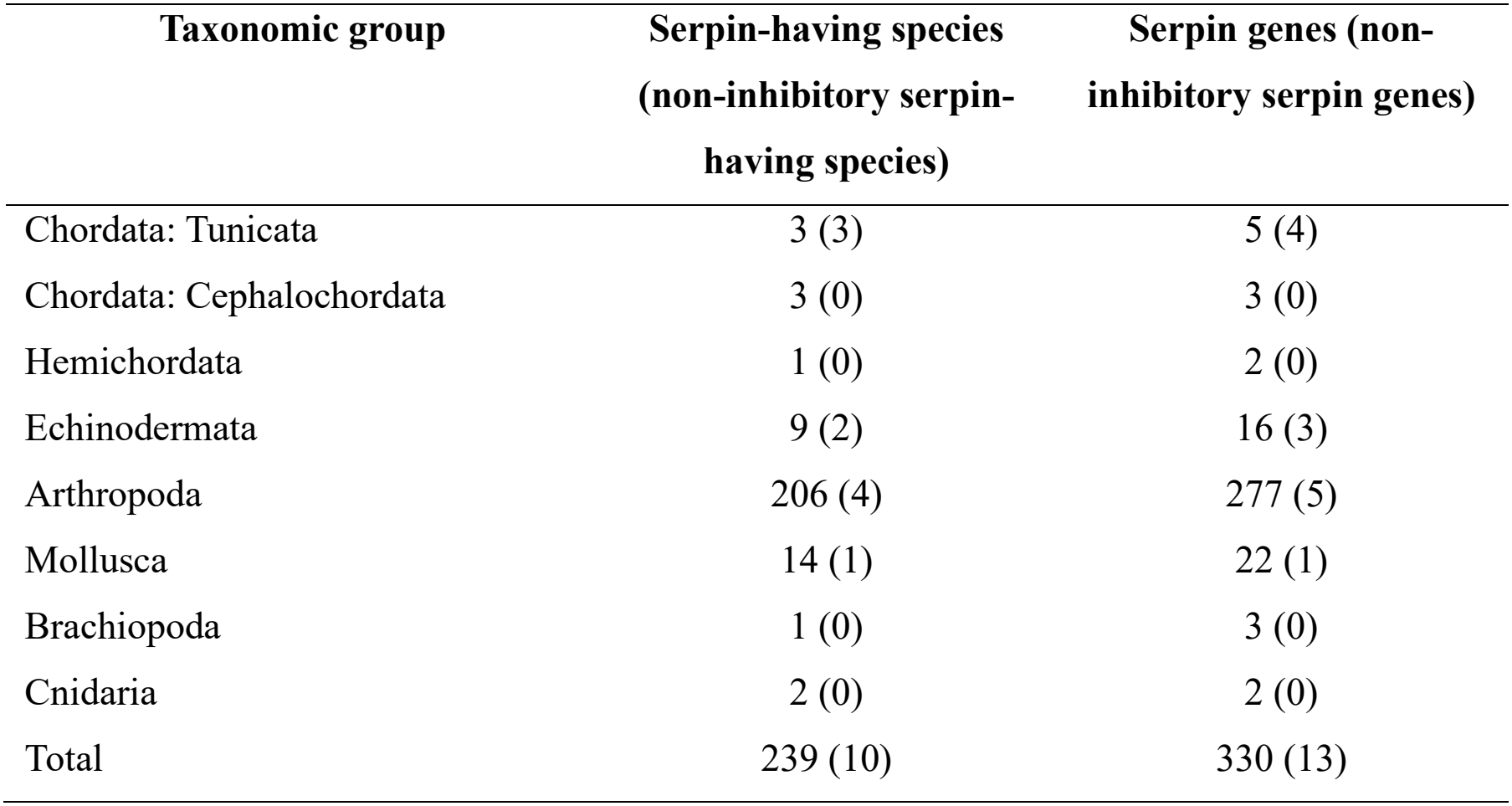
Taxonomic distribution of putative ER-resident serpins and their non-inhibitory subset.

| **Taxonomic group** | **Serpin-having species (non-inhibitory serpin-having species)** | **Serpin genes (non-inhibitory serpin genes)** |
|---|---|---|
| Chordata: Tunicata | 3 (3) | 5 (4) |
| Chordata: Cephalochordata | 3 (0) | 3 (0) |
| Hemichordata | 1 (0) | 2 (0) |
| Echinodermata | 9 (2) | 16 (3) |
| Arthropoda | 206 (4) | 277 (5) |
| Mollusca | 14 (1) | 22 (1) |
| Brachiopoda | 1 (0) | 3 (0) |
| Cnidaria | 2 (0) | 2 (0) |
| Total | 239 (10) | 330 (13) |

Unlike most other serpins, HSP47 lacks protease inhibitory activity [5] (Hirayoshi K *et al*., 1991). In contrast, our candidate set included sequences of known inhibitory serpins from the arthropod *Drosophila melanogaster* [29–31] (Osterwalder T *et al*., 2004; Richer MJ *et al*., 2004; Oley M *et al*., 2004) and the cephalochordate *Branchiostoma lanceolatum* [32] (Bentele C *et al*., 2006). Inhibitory serpins share a conserved motif in the hinge region of the reactive center loop (RCL) [33, 34] (Huntington JA *et al*., 2000; Gettins PGW, 2002). Most candidate sequences (317 of 330) contained this motif. Putative ER-resident serpins lacking this motif were found in ascidians (tunicates), sea urchins (echinoderms), ants (arthropods), and octopuses (molluscs). At least in arthropods and molluscs, these putative non-inhibitory serpins were not widely conserved, accounting for only 5 of 277 and 1 of 22 putative ER-resident serpin genes, respectively (Table 1).

### Evaluation of collagen-binding activity of ER-resident serpins

HSP47 binds collagen with high affinity by recognizing Arg at the Yaa position of the triple helix [35] (Koide T *et al*., 2006), and this residue is commonly found in collagen sequences across species. In the crystal structure of HSP47 in complex with a collagen-mimetic peptide (CMP), D385 forms a salt bridge with the Yaa-position Arg [36] (Widmer C *et al*., 2012). R222, L381, and Y383 also contribute to collagen binding through interactions with residues surrounding this Arg [36, 14] (Widmer C *et al*., 2012; Syx D *et al*., 2021). Because of the large number of putative ER-resident serpins in invertebrates, we examined conservation at these four positions in those from model organisms with well-characterized genomes and those with non-inhibitory RCLs (Fig. 1). Among these four residues, D385, R222, and Y383 are strictly conserved in vertebrate HSP47, whereas the position corresponding to L381 in HsaHSP47 is occupied by an aliphatic residue (Fig. 1). In contrast, among the putative ER-resident serpins from invertebrates examined, only tunicate serpins showed this conservation pattern at all four positions, suggesting that the other candidates may lack HSP47-like collagen-binding activity.

**Figure 1.**
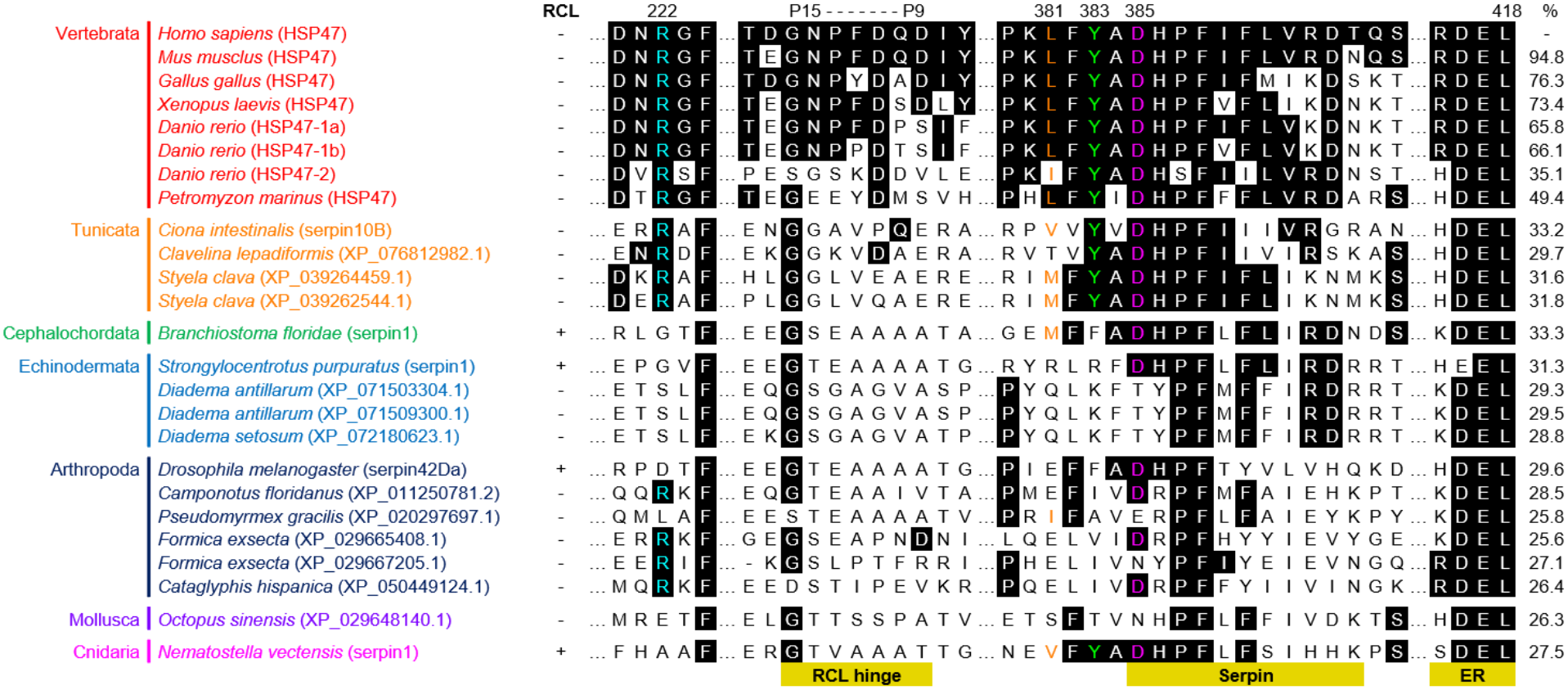
Selected regions of a multiple sequence alignment of vertebrate HSP47s and invertebrate HSP47 candidates. The alignment was generated from full-length amino acid sequences using ClustalX 2.1. Residue numbering follows HsaHSP47. Residues identical to those in HsaHSP47 are shaded in black, and values on the right indicate amino acid sequence identity (%) to HsaHSP47. The presence (+) or absence (−) of an inhibitory RCL is indicated to the left of the alignment. The RCL hinge region, the 11-residue serpin signature motif, and the C-terminal ER retrieval signal are labeled below the alignment as “RCL hinge”, “Serpin”, and “ER”, respectively. Positions corresponding to HsaHSP47 R222, Y383, and D385 are highlighted in cyan, green, and magenta, respectively. L381 and aliphatic residues at the corresponding position are highlighted in orange.

To experimentally test the predictions from our sequence analysis, we recombinantly produced representative vertebrate HSP47s and invertebrate HSP47 candidates as GST fusion proteins using *E. coli* as a host. In a solid-phase binding assay (pull-down assay) using bovine dermal type I collagen-immobilized beads, all vertebrate HSP47s tested bound collagen (Fig. 2). The putative ER-resident serpin Cin-spn10B from the tunicate *Ciona intestinalis* also bound type I collagen, although it had not been annotated as HSP47. In contrast, no collagen binding was detected for the other invertebrate candidates tested, consistent with our sequence-based predictions.

**Figure 2.**
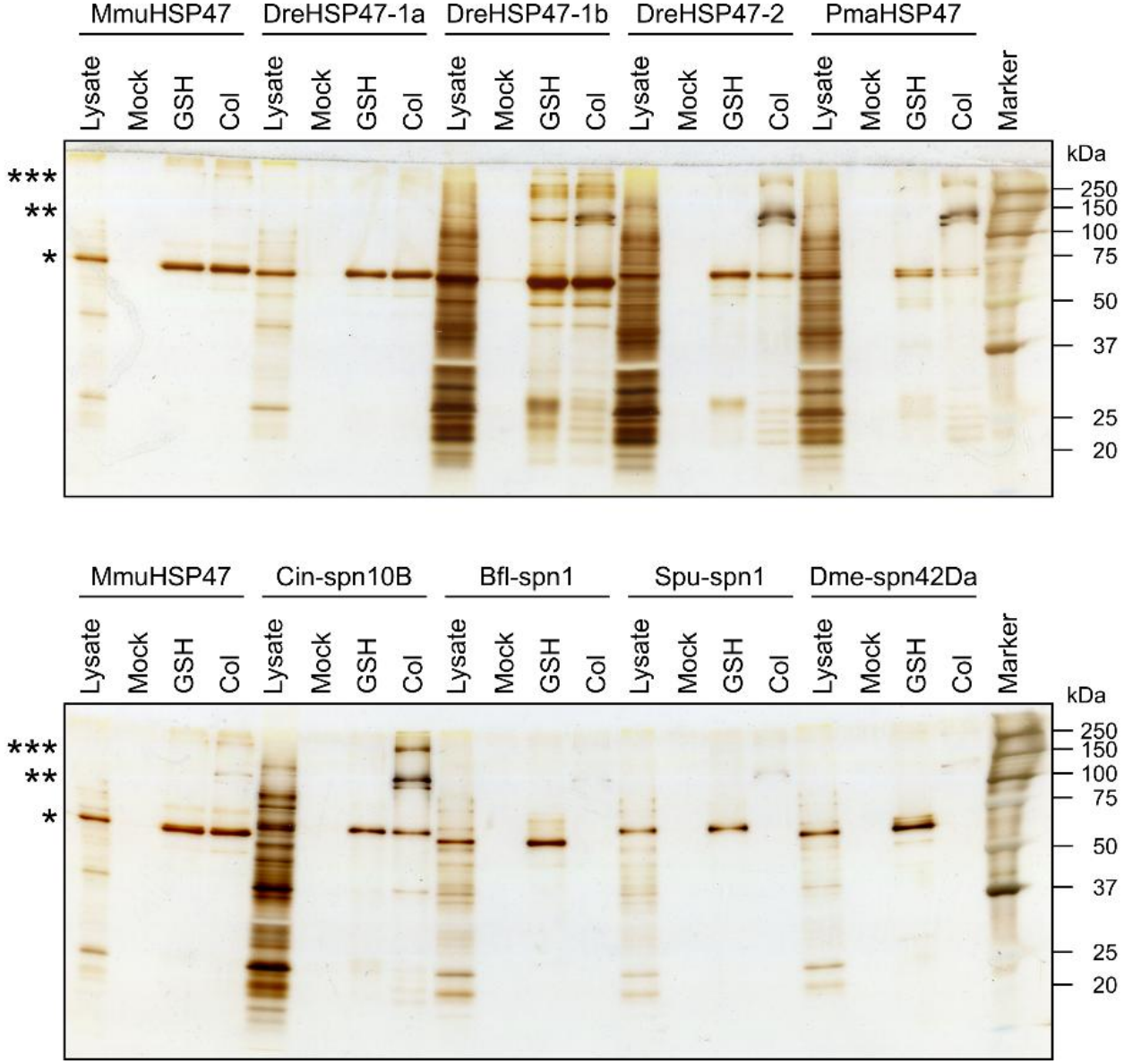
Assessment of collagen binding by vertebrate HSP47s and invertebrate HSP47 candidates using an affinity bead-based pull-down assay. Each lysate sample was loaded at 10% of the lysate-equivalent amount represented by the corresponding pull-down sample. Because DreHSP47-1b, DreHSP47-2, PmaHSP47, and Cin-spn10B were expressed at lower levels in *E. coli* than the other proteins, the corresponding samples were loaded at 10 times the amount used for the other samples in SDS-PAGE analysis. Bead labels are as follows: Mock, beads without an immobilized ligand; GSH, glutathione beads used as a recovery control for GST fusion proteins; Col, beads with immobilized bovine dermal type I collagen. GST, glutathione S-transferase; GSH, reduced glutathione. Proteins were analyzed by SDS-PAGE under non-reducing conditions and visualized by silver staining. GST–serpins are indicated by single asterisks (*), and collagen α chains and β components eluted from the beads are indicated by double (**) and triple (***) asterisks, respectively. Abbreviations: Hsa, *Homo sapiens*; Mmu, *Mus musculus*; Dre, *Danio rerio*; Pma, *Petromyzon marinus*; Cin, *Ciona intestinalis*; Bfl, *Branchiostoma floridae*; Spu, *Strongylocentrotus purpuratus*; Dme, *Drosophila melanogaster*.

### Conformational requirements of collagen for the interactions with the serpin proteins

Unlike typical molecular chaperones that target unfolded portions of client proteins, mammalian HSP47 specifically recognizes a correctly folded triple-helical conformation [37] (Koide T *et al*., 2002). To examine whether collagen binding by non-mammalian vertebrate HSP47 and Cin-spn10B also depends on the triple-helical conformation, we used a binding assay based on the yeast two-hybrid (Y2H) system [38] (Masuda R *et al*., 2024). In this system, a serpin fused to the GAL4 DNA-binding domain (BD) and a CMP fused to the GAL4 activation domain (AD) are co-expressed in yeast cells, and their interaction is detected by the growth of blue colonies on the selection plates. We used (PGP)_n_ (n = 10, 11, 12, 13, 16, or 23) as CMPs. Although mammalian HSP47 primarily recognizes Yaa-position Arg, it also binds to triple helices formed by Gly-Pro-Pro repeats [39] (Koide T *et al*., 1999). An advantage of this sequence is that thermal stability of its triple helix increases with peptide chain length [40] (Persikov AV *et al*., 2005). We therefore examined the dependence of binding on the triple-helical conformation by varying both CMP chain length and yeast culture temperature (16, 23, and 30 °C).

Among the serpins tested, interactions with (PGP)_n_ were detected for most vertebrate HSP47s (Fig. 3). For these HSP47s, interactions were detected with longer CMPs and at lower culture temperatures, conditions that favor triple helix-formation. In contrast, DreHSP47-2 and Cin-spn10B showed no detectable interactions with (PGP)_n_, despite their binding to type I collagen in the pull-down assay (Fig. 2). The other invertebrate candidates also showed no detectable interactions with (PGP)_n_, consistent with the pull-down results.

**Figure 3.**
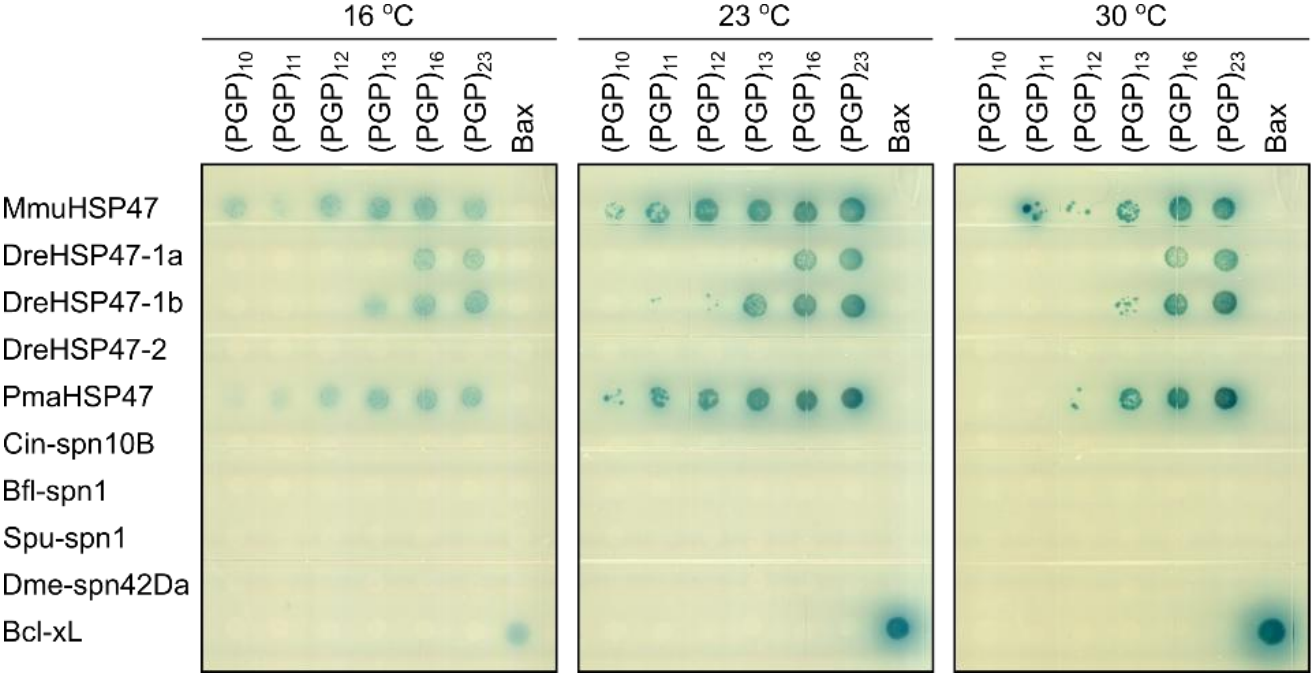
Evaluation of triple-helix-dependent binding by serpins using a Y2H-based assay. Growth of blue colonies indicates an interaction between the corresponding BD-fused serpin and AD-fused CMP. Following mating, yeast cells were cultured in parallel at 16, 23, and 30 °C for 9 days. Bcl-xL and Bax served as controls for triple-helix-independent two-hybrid interactions.

### Cin-spn10B recognizes the collagen triple helix in a Yaa-position Arg-dependent manner

Because the phylogenetic relationship between Cin-spn10B and vertebrate serpins is difficult to resolve, we examined the possibility that it is a collagen-binding serpin other than HSP47. Pigment epithelium-derived factor (PEDF) is a serpin conserved in vertebrates and classified in group V4. Among known serpins other than HSP47, PEDF is the only secreted collagen-binding serpin, but its sequence specificity is distinct from that of HSP47 [41] (Sekiya A *et al*., 2011). We therefore modified the Y2H system described above and examined binding to CMPs with different sequences to determine whether the collagen-binding specificity of Cin-spn10B is closer to that of HSP47 or PEDF. These CMPs contained a nine-residue variable region (xGxxGxxGx) flanked by triple helix-stabilizing (PGP)_10_ regions (Fig. 4A). For the variable region, we used PGPPGPPGP, which matches the flanking regions; RGPPGPRGP, which contains Arg at the Yaa position, a preferred binding site for mammalian HSP47; and binding sequences identified for other collagen-binding proteins (Table S2). In addition to MmuHSP47 and PEDF, we tested three collagen-binding domains from proteins outside the serpin superfamily: the integrin α1 I domain, the integrin α2 I domain, and the von Willebrand factor (vWF) A3 domain.

**Figure 4.**
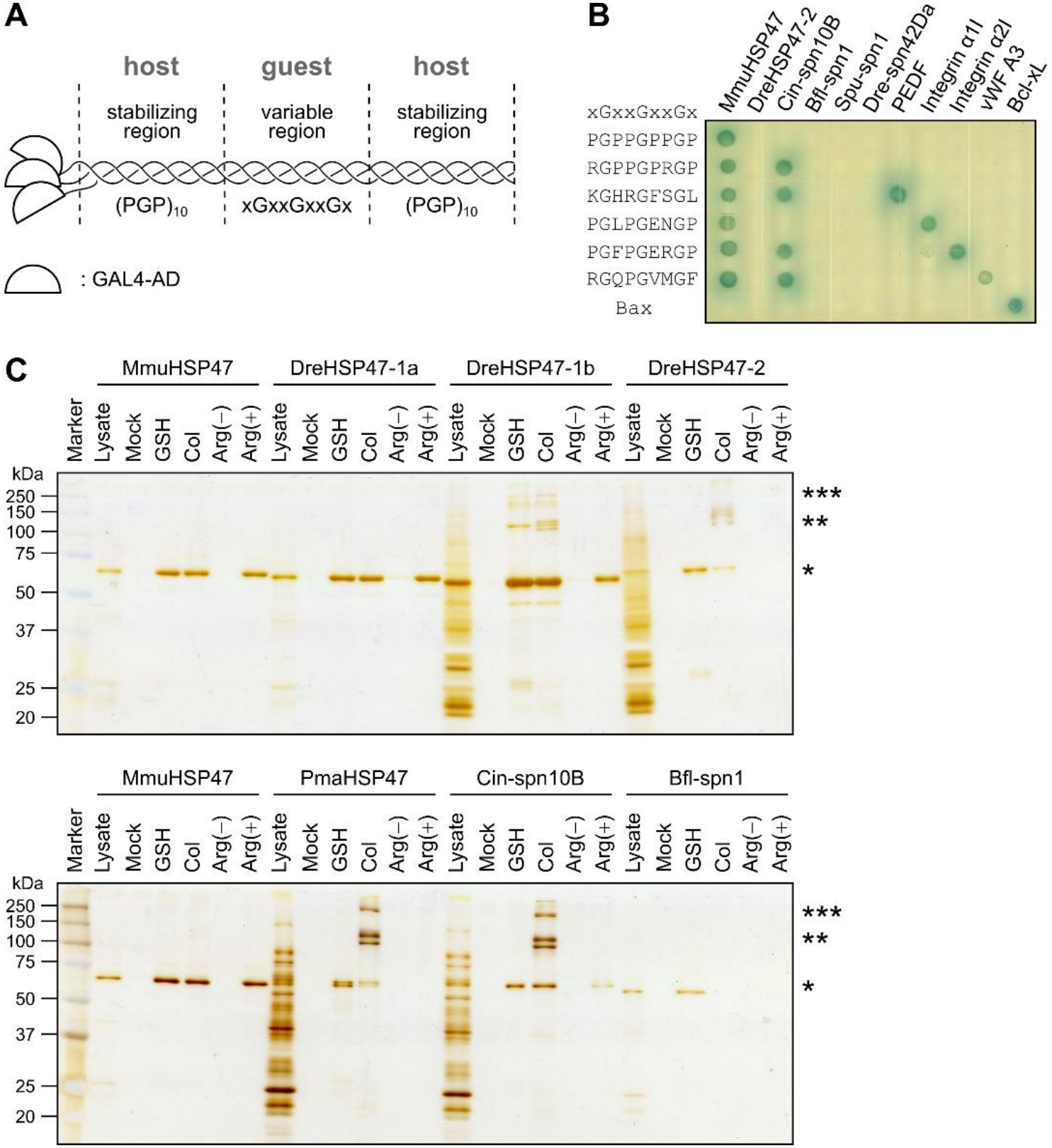
Evaluation of the binding specificities of vertebrate HSP47s and invertebrate HSP47 candidates. (A) Design of AD-fused CMPs used in the Y2H system. The CMPs contained a 9-residue variable region (guest) flanked by triple helix-stabilizing regions (host). (B) Comparison of binding sequence specificities using the Y2H system. HSP47 candidates and known collagen-binding proteins (MmuHSP47, PEDF, integrin α1I and α2I domains, and vWF A3 domain) were expressed as BD fusions, whereas the CMPs were expressed as AD fusions. Yeast cells were cultured at 16 °C for 10 days. (C) Pull-down assay using affinity beads. Two CMPs were used: one containing Arg at the Yaa position, a binding site for mammalian HSP47 (Arg(+); (POG)_4_PRG(POG)_5_-amide), and one lacking this residue (Arg(−); (POG)_10_-amide). O denotes 4-hydroxyproline. GST–serpins are indicated by single asterisks (*), and collagen α chains and β components eluted from the beads are indicated by double (**) and triple (***) asterisks, respectively.

Cin-spn10B interacted with CMPs containing RGPPGPRGP, KGHRGFSGL, PGFPGERGP, or RGQPGVMGF in the guest region, but showed no detectable interactions with those containing PGPPGPPGP or PGLPGENGP (Fig. 4B). All CMPs that interacted with Cin-spn10B contained Arg at the Yaa position, a strong binding site for mammalian HSP47, whereas the two CMPs that showed no detectable interactions lacked Arg at this position. Because MmuHSP47 binds to the (PGP)_n_ sequence in the host (stabilizing) regions, interactions were detected with all CMPs tested, whereas the other known collagen-binding proteins interacted only with CMPs containing their respective binding sequences in the guest (variable) region. These findings suggest that Cin-spn10B binds to collagenous triple helices with a sequence specificity distinct from those of at least PEDF and the other collagen-binding proteins tested. To further examine the specificity of Cin-spn10B for Arg at the Yaa position, we performed pull-down assays using chemically synthesized CMPs (Fig. 4C). Cin-spn10B bound to the CMP containing Arg at the Yaa position (Arg(+); (POG)_4_PRG(POG)_5_-amide) but showed no detectable binding to the CMP lacking this residue (Arg(−); (POG)_10_-amide). The same binding pattern was observed for the vertebrate HSP47s MmuHSP47, DreHSP47-1a, and DreHSP47-1b. These results suggest that the sequence specificity of Cin-spn10B is not identical but is highly similar to that of mammalian HSP47 and distinct from that of PEDF.

Bfl-spn2, a paralog of the putative ER-resident serpin Bfl-spn1 from the cephalochordate *Branchiostoma floridae*, has been reported [22] (Ragg H *et al*., 2009), but was not annotated in the NCBI dataset used in this study. The two proteins share 83.7% amino acid sequence identity, and both contain an ER retrieval signal and an RCL motif characteristic of inhibitory serpins; neither protein shows the HSP47-like conservation pattern at all four collagen-binding positions (Fig. S1). Because cephalochordates are the sister group to the clade comprising tunicates and vertebrates, we also tested Bfl-spn2 for interactions with CMPs to help clarify the evolutionary origin of HSP47 (Fig. S2). Consistent with our sequence-based prediction, Bfl-spn2, like Bfl-spn1, showed no detectable binding in any of the assays.

### Protease inhibitory activity was confirmed in collagen-nonbinding putative ER-resident serpins from invertebrates

To examine whether the putative ER-resident serpins from invertebrates lacking collagen-binding activity are functional proteins, we evaluated the protease inhibitory activity. It has previously been reported for an ortholog of Bfl-spn1 from the lancelet *Branchiostoma lanceolatum* [32] (Bentele C *et al*., 2006), and for Dme-spn42Da, a putative ER-resident serpin from the fruit fly [29–31] (Osterwalder T *et al*., 2004; Richer MJ *et al*., 2004; Oley M *et al*., 2004). Sequence analysis suggested that most putative ER-resident serpins, which are widely distributed in invertebrates, are inhibitory serpins (Table 1). To test this prediction, we incubated trypsin with purified GST–serpins and measured inhibitory activity using the fluorogenic peptide substrate pERTKR-MCA. Trypsin inhibition was observed for Bfl-spn1, Spu-spn1, and Dme-spn42Da, all of which contain Arg, a residue recognized by trypsin, in the putative substrate region of the RCL (Fig. 5). No trypsin inhibition was detected for MmuHSP47 or Cin-spn10B, both of which have non-inhibitory RCLs. Because Bfl-spn2, a putative inhibitory serpin and a paralog of Bfl-spn1, has Leu-Ile-Leu-Leu in the putative substrate region of its RCL, we tested its inhibitory activity against subtilisin as well as trypsin, but detected no inhibition of either protease (data not shown).

**Figure 5.**
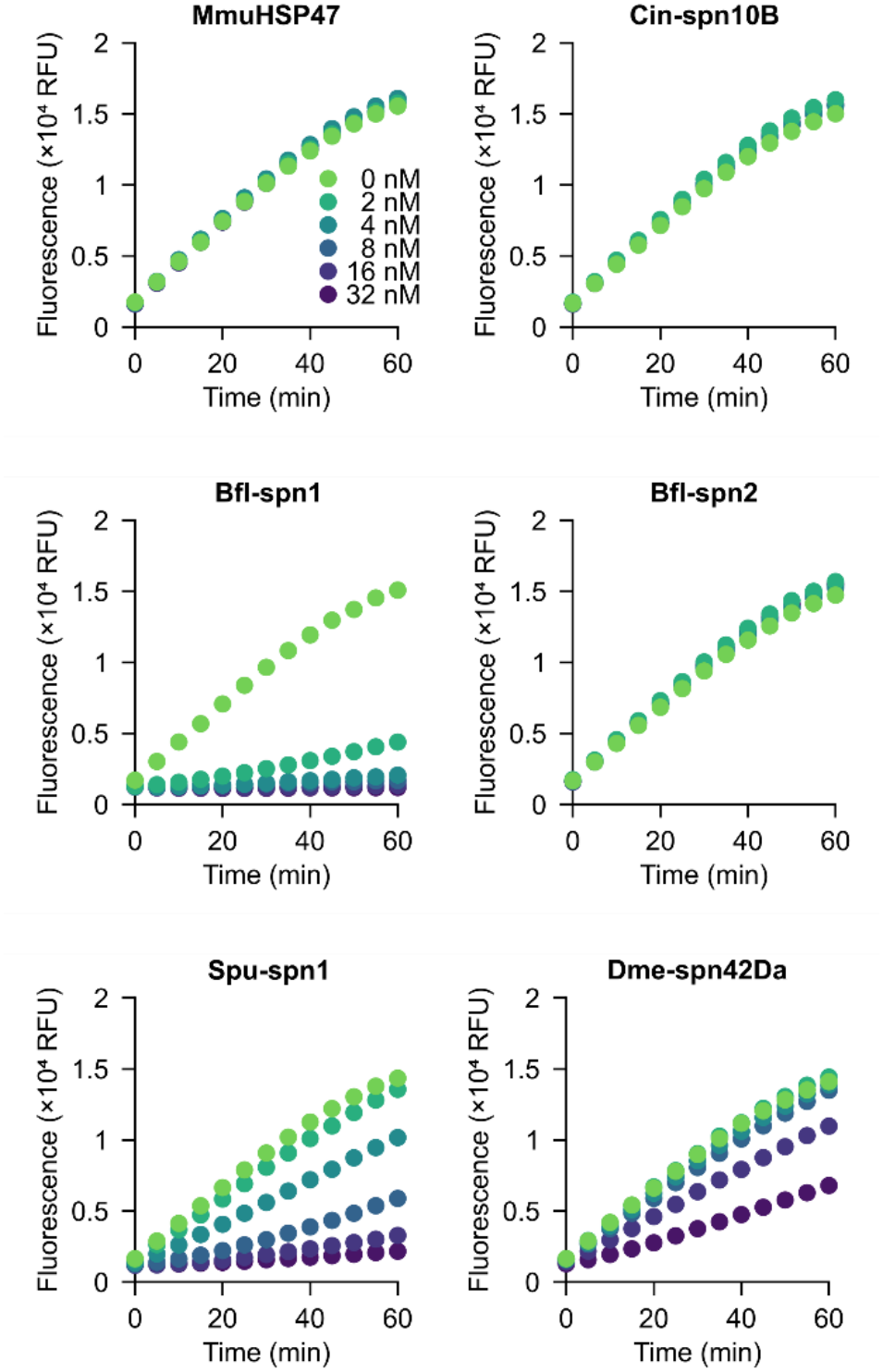
Assessment of the trypsin-inhibitory activity of invertebrate ER-resident serpins. Recombinant GST–serpins (0–32 nM) were incubated with 2 nM trypsin to allow serpin-trypsin complex formation. pERTKR-MCA was then added to a final concentration of 10 μM, and residual trypsin activity was determined from the increase in fluorescence intensity. All assays were performed at 25 °C. λ_ex_, 360 nm; λ_em_, 444 nm.

### *Cin-spn10* knockdown increases tail and notochord morphological defects in *Ciona* embryos

During embryonic development in *Ciona*, collagen is required for the coordinated elongation of the notochord and epidermis [42, 43] (Popsuj *et al*., 2023; Peng *et al*., 2023). HSP47 is essential for collagen biosynthesis in mammals, and Cin-spn10B has an HSP47-like collagen-binding specificity. We therefore performed morpholino oligonucleotide (MO)-mediated knockdown to examine whether Cin-spn10B is involved in notochord morphogenesis in *Ciona*. The splice variants Cin-spn10A and Cin-spn10B differ only in the final exon but share the translation initiation region. The ATG MO used in this study therefore does not distinguish between the two isoforms. At the mid-tailbud II stage, most control MO-injected embryos showed clear tail elongation and continuous notochord cell alignment. In contrast, *Cin-spn10* ATG MO-injected embryos showed a marked increase in the incidence of tail and notochord morphological defects (Fig. 6A). Embryos with poorly defined tail morphology and/or discontinuous notochord cell alignment were classified as having severe defects, whereas those showing tail bending and/or abnormal notochord cell alignment without these severe features were classified as having mild defects. Most *Cin-spn10* ATG MO-injected embryos showed severe defects and a smaller proportion had mild defects (Fig. 6B).

**Figure 6.**
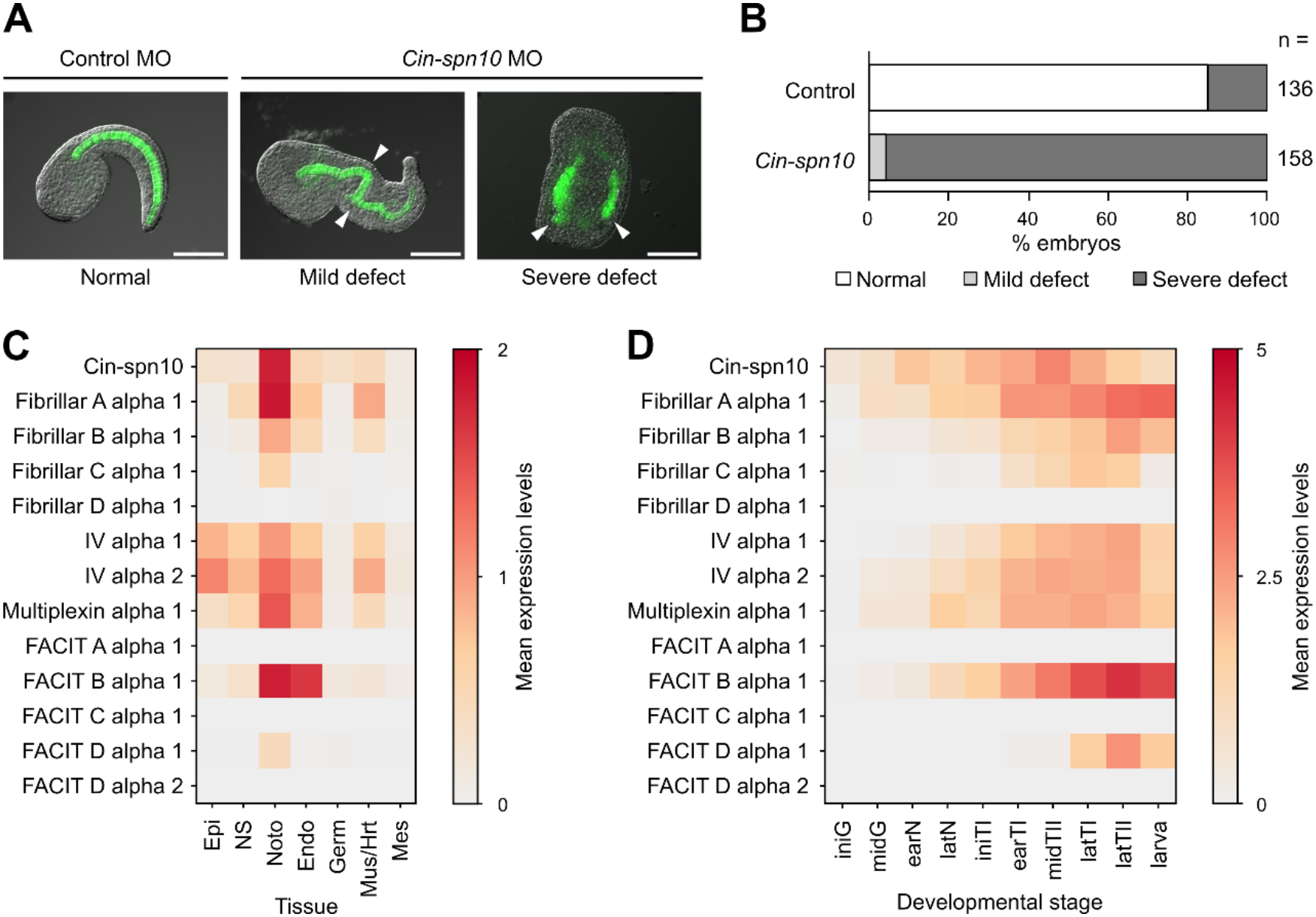
Morphological defects in *Cin-spn10* knockdown embryos and expression profiles of *Cin-spn10* and collagen genes. (A) Representative confocal images of control MO- and *Cin-spn10* ATG MO-injected embryos at the mid-tailbud II stage. Notochord cells were visualized using the *Ci-Bra*>GFP transgenic line. Embryos were classified as normal, mild defects, or severe defects based on tail morphology and notochord cell alignment. White arrowheads indicate regions of abnormal or discontinuous notochord cell alignment. Scale bar, 100 μm. (B) Frequencies of the phenotypic classes in control MO- and *Cin-spn10* ATG MO-injected embryos. The numbers of embryos scored in three independent experiments using different batches of embryos were pooled. (C, D) Heat maps showing mean expression of *Cin-spn10* and collagen genes in the published single-cell RNA-seq dataset GSE131155. Mean expression values are shown by tissue class in (C) and by developmental stage in notochord cells in (D). Tissue and developmental stage annotations were obtained from the original dataset. Abbreviations: Epi, epidermis; NS, nervous system; Noto, notochord; Endo, endoderm; Germ, germ cells; Mus/Hrt, muscle and heart; Mes, mesenchyme; ini, initial; ear, early; mid, middle; lat, late; G, gastrula; N, neurula; T, tailbud.

To relate the knockdown phenotype to collagen gene expression during *Ciona* embryogenesis, we analyzed the tissue specificity and developmental expression patterns of *Cin-spn10* and collagen genes using the published single-cell RNA-seq dataset GSE131155 [44] (Cao C *et al*., 2019). *Cin-spn10* was most highly expressed in the notochord cluster, where many collagen genes, including those encoding fibrillar and basement membrane collagens, were also expressed (Fig. 6C). In the notochord cluster, *Cin-spn10* expression peaked at the mid-tailbud stage, and many collagen genes reached their highest expression levels at the late tailbud stage (Fig. 6D). These stages correspond to the period of coordinated elongation of the notochord and epidermis [43] (Peng *et al*., 2023). Given the collagen-binding specificity of Cin-spn10B, these results suggest that this serpin is involved in the formation of collagen-rich ECM during notochord morphogenesis.

## Discussion

Although the importance of HSP47 in mammalian collagen biosynthesis has been extensively studied, there is still no consensus on its phylogenetic distribution. Some studies have suggested that HSP47 is restricted to vertebrates [16] (Kumar A et al., 2017), whereas others have reported its presence in arthropods [23] (Sepulveda D et al., 2018) and cnidarians [24] (Kingsley RJ et al., 2003). However, direct functional studies have focused mainly on mammalian and avian HSP47, whereas studies in other taxa have largely relied on phylogenetic analyses based on gene structure and gene expression analyses. In this study, to identify the animal lineages in which HSP47 assists collagen biosynthesis, we first examined the distribution of serpins with sequence features associated with mammalian HSP47 function. Serpins with a C-terminal ER retrieval signal were found across a broad range of metazoans; however, only vertebrate HSP47 and tunicate serpins had both a non-inhibitory RCL and the HSP47-like conservation pattern at all four procollagen-binding positions (Fig. 1). Consistent with these findings, HSP47s from diverse vertebrates and the tunicate serpin Cin-spn10B bound collagen *in vitro* (Fig. 2). Cin-spn10B shares binding specificity for Arg at the Yaa positions in collagenous triple helices with mammalian HSP47 and the ray-finned fish paralogs closely related to mammalian HSP47 (Fig. 4). In contrast, binding preference for Arg-containing triple helices could not be confirmed for DreHSP47-2 and PmaHSP47, relatively early-branching HSP47s. It remains unclear whether these proteins differ from other HSP47s in binding sequence specificity or whether their binding to the tested CMPs was simply too weak to detect. Nevertheless, HSP47 paralogs specific to ray-finned fish may have undergone functional differentiation and become specialized for particular collagen paralogs. Although the specific relationships between collagen paralogs and individual HSP47s remain unclear, correlated expression changes were observed between *col1a1* and *hsp47-like* and between *col1a2* and *hsp47* in grass carp (*Ctenopharyngodon idella*) following aerobic exercise [45] (Liang X *et al*., 2021).

To determine whether Cin-spn10B, a candidate invertebrate HSP47, functions *in vivo*, we performed *Cin-spn10* knockdown in *Ciona* embryos (Fig. 6A, B). *Cin-spn10* knockdown caused morphological abnormalities ranging from tail and notochord defects to malformations of the entire embryo. These abnormalities were similar to the defects in notochord cell arrangement and elongation previously reported following fibrillar collagen knockdown in *Ciona*, but appeared more severe [42, 43] (Popsuj et al., 2023; Peng H *et al*., 2023). In mice, HSP47 gene knockout causes more severe developmental defects than type I collagen deficiency [9] (Nagai N *et al*., 2000), and HSP47 is required for the maturation of multiple collagen types, including type IV collagen [46] (Matsuoka Y *et al*., 2004). These findings support the possibility that the more severe phenotype following Cin-spn10 knockdown reflects impaired maturation of multiple collagen types with spatially and temporally coordinated expression profiles (Fig. 6C, D).

Although ER-resident serpins are present in invertebrates other than tunicates, non-inhibitory serpins are not conserved across these lineages (Table 1), and none showed the HSP47-like amino acid conservation pattern at all four procollagen-binding positions (Fig. 1). Consistent with their sequence features, these serpins showed no detectable binding to collagenous triple helices in multiple assay systems (Figs. 2–4). In contrast, inhibition of trypsin was observed for ER-resident serpins containing Arg in the putative cleavage site of the RCL (Fig. 5), consistent with previous studies [29–32] (Osterwalder T *et al*., 2004; Richer MJ *et al*., 2004; Oley M *et al*., 2004; Bentele C *et al*., 2006). These findings suggest that ER-resident serpins from non-tunicate invertebrates, although functionally active, do not function as HSP47. Some invertebrate ER-resident serpins have previously been linked to neuroserpin, a mammalian inhibitory serpin, through conserved microsynteny and similarities in their C-terminal targeting sequences [47, 29] (Kumar A *et al*., 2008; Osterwalder T *et al*., 2004). Further phylogenetic analysis is needed to determine whether HSP47 and the neuroserpin lineage share an ER-resident serpin ancestor or acquired ER retrieval signals independently.

We therefore propose that HSP47 was acquired in the common ancestor of tunicates and vertebrates, after the divergence of cephalochordates (Fig. 7). Given that collagen is present in all multicellular animals, HSP47 emerged considerably later than collagen. This suggests that HSP47 was not originally required for procollagen triple helix-formation. We previously proposed that HSP47-mediated thermal stabilization of the procollagen triple helix may have promoted collagen molecular evolution by compensating externally for mutation-induced losses of intrinsic thermal stability [6] (Fujii KK *et al*., 2019). Molecular evolution of collagen is particularly pronounced in the vertebrate lineage, as exemplified by gene family expansion [48–50] (Wada H *et al*., 2006; Haq F *et al*., 2019; Root ZD *et al*., 2022), diversification of sequences and domain structures [49] (Haq F *et al*., 2019), and the acquisition of novel collagen receptors and their binding sites [51, 52] (Chouhan *et al*., 2014; Tulla M *et al*., 2007). Although the effects of this diversification on triple helix-formation remain incompletely understood, HSP47 may have compensated externally for thermal instability that likely arose randomly during this process. Such compensation would have allowed mutations that might otherwise have been eliminated to persist. In particular, mammalian type I procollagen has such low intrinsic thermal stability that HSP47 is required for its proper folding at body temperature [53, 6] (Leikina E *et al*., 2002; Fujii KK *et al*., 2019). This low thermal stability could reflect either of two evolutionary processes: as body temperature increased in homeotherms, HSP47 may have maintained collagen molecular diversity, which trades off against the thermal stability of the triple helix, to the limit possible with its assistance; or it may have permitted further diversification that rendered triple helices intrinsically unstable at body temperature. This hypothesis is conceptually consistent with the evolutionary capacitor model proposed for HSP90 by Rutherford and Lindquist. Their pioneering study suggested that HSP90 could promote evolution by buffering the phenotypic effects of genetic variation [54] (Rutherford SL and Lindquist S, 1998). HSP47 may similarly have facilitated the molecular evolution of its specific client, collagen. The timing of HSP47 acquisition inferred in this study precedes collagen functional expansion and the emergence of external destabilizing conditions, supporting the hypothesis that HSP47 functioned as a molecular evolutionary capacitor.

**Figure 7.**
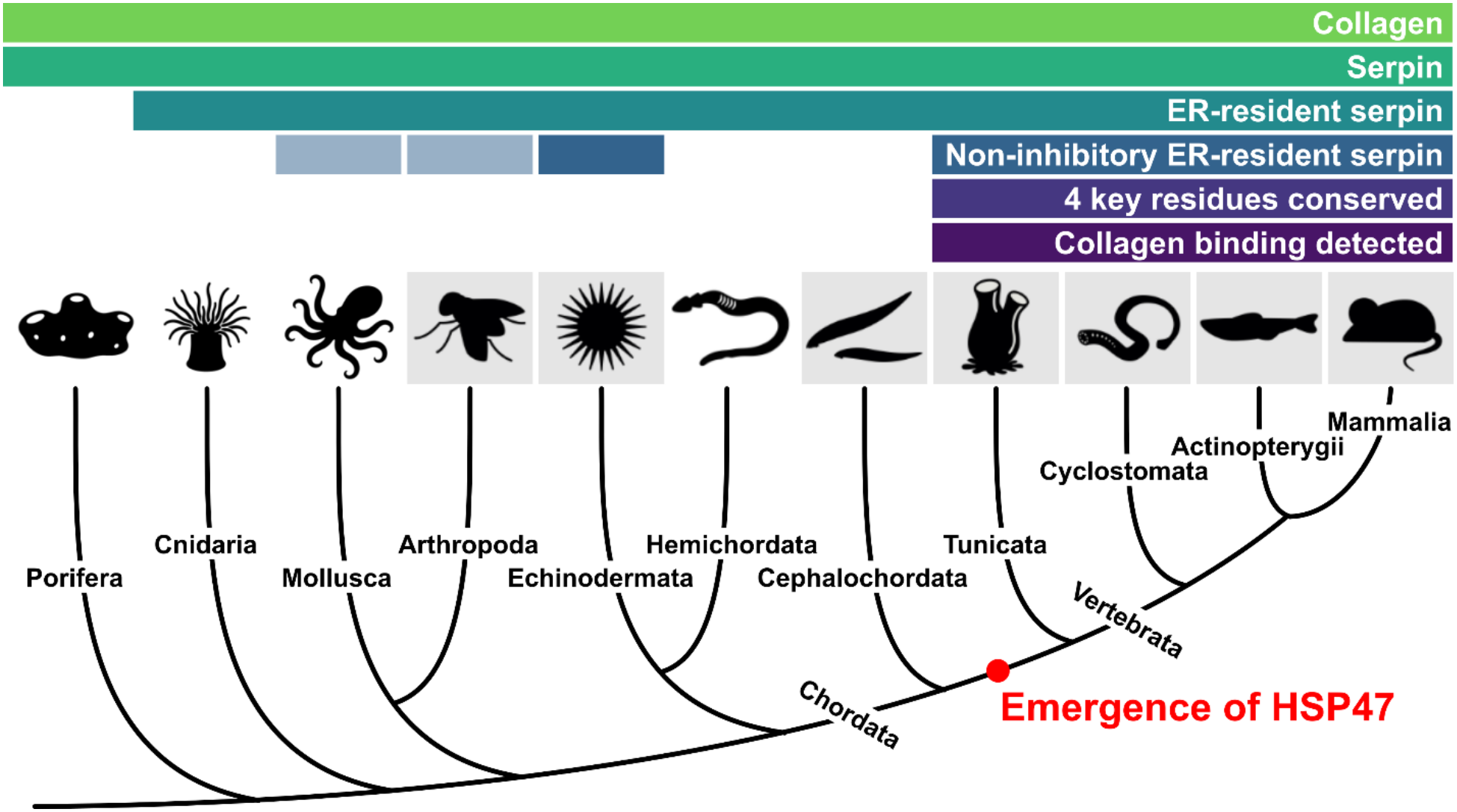
Proposed evolutionary origin of HSP47. The red circle indicates the inferred emergence of HSP47 after cephalochordate divergence but before the tunicate–vertebrate split. Horizontal bars indicate the lineages in which each feature has been reported or identified. Putative ER-resident serpins were defined by an N-terminal signal peptide and a C-terminal ER retrieval signal, and their non-inhibitory status was inferred from their RCL sequences. Pale blue segments indicate restricted occurrence of putative non-inhibitory ER-resident serpins within the corresponding lineages. “4 key residues conserved” denotes conservation of residues corresponding to HsaHSP47 Arg222, Tyr383, and Asp385, together with an aliphatic residue at the Leu381-equivalent position. Gray shading indicates the taxonomic groups from which representative serpins were experimentally tested for collagen binding.

## Methods

### Retrieval and sequence analysis of serpin sequences

Putative invertebrate ER-resident serpin sequences were identified by PHI-BLAST against the NCBI Reference Proteins database, using HsaHSP47 as the query and [KRHQSA]-[DENQ]-E-L as the PHI pattern for an ER retrieval signal [27, 28]. Sequences of 350–500 amino acids predicted by SignalP 6.0 to contain an N-terminal signal peptide were retained, yielding 330 HSP47 candidate sequences. To identify putative non-inhibitory ER-resident serpins, sequences containing the inhibitory serpin motif G-[AGCSTV]-[EQVK]-A-[AGSTV]-[AGSTV]-[AGSTVM] in the RCL hinge region [34] were excluded from this set. Vertebrate HSP47 sequences were retrieved from the NCBI database. Multiple sequence alignments were generated using ClustalX 2.1. The serpin signature motif was identified using the PROSITE pattern PS00284. Accession numbers for the vertebrate HSP47s and invertebrate HSP47 candidates included in the alignments are listed in Table S1.

### Construction of serpin expression plasmids and strains

Plasmids encoding DreHSP47-1a (Asn18–Leu403), DreHSP47-1b (Asp19–Leu405), DreHSP47-2 (Ser22–Leu414), PmaHSP47 (Ala20–Leu441), Cin-spn10B (Lys18–Leu407), Bfl-spn1 (Arg19–Leu407), Bfl-spn2 (Glu19–Leu406), Spu-spn1 (Val43–Leu432), and Dme-spn42Da (Ala29– Leu424) were synthesized by FASMAC (Kanagawa, Japan). Each insert was cloned into *the* EcoRI and *SalI* sites of the pUCFa vector and subsequently subcloned into pGEX-5X-1 and pGBKT7 using the same restriction sites. The resulting constructs were introduced into *E. coli* strain HST08. After plasmid purification, the pGEX-5X-1 constructs were introduced into *E. coli* strain Rosetta2, and the corresponding pGBKT7 constructs were introduced into yeast strain Y2H Gold (TaKaRa Bio, Shiga, Japan).

### Solid-phase peptide synthesis

Peptides were manually synthesized by Fmoc-based solid-phase synthesis on Rink Amide AM resin LL (Sigma-Aldrich, St. Louis, MO, USA), using 9-fluorenylmethoxycarbonyl protection. Coupling reactions were performed for at least 2 h with Fmoc-amino acids, *N*,*N*′-diisopropylcarbodiimide, and 1-hydroxybenzotriazole in *N*,*N*-dimethylformamide. Peptides were cleaved from the resin and deprotected by treatment with trifluoroacetic acid (TFA)/H_2_O/*m*-cresol/thioanisole/1,2-ethanedithiol (82.5:5:5:5:2.5, v/v) or TFA/H_2_O (82.5:17.5, v/v) at room temperature for 2 or 4 h. All peptides were purified by reversed-phase HPLC (RP-HPLC) using a linear gradient of acetonitrile in water, both containing 0.05% TFA (Fig. S4). Peptide identities were confirmed by matrix-assisted laser desorption/ionization time-of-flight mass spectrometry (MALDI-TOF MS) (Fig. S5).

### Circular dichroism (CD) spectroscopy

CD spectra were recorded from 190 to 260 nm at 4, 25, and 85 °C on a J-820 CD spectropolarimeter (JASCO, Tokyo, Japan) using a quartz cell with a path length of 0.5 mm (Fig. S6). Peptides dissolved in PBS at 200 μM were heated at 95 °C for 5 min, cooled at room temperature for 10 min, and stored at 4 °C overnight to allow triple helix-formation. Three scans were recorded and averaged for each spectrum. Spectra were expressed as mean residue ellipticity, [θ]_mrw_. A triple-helix melting curve was obtained by monitoring the CD signal at 225 nm while increasing the temperature from 4 to 85 °C at a heating rate of 18 °C h⁻^1^.

### Solid-phase binding assay (pull-down assay)

Affinity beads were prepared by coupling collagen or chemically synthesized CMPs to CNBr-activated Sepharose 4B (Cytiva) according to the manufacturer’s instructions. For each pull-down assay, an *E. coli* lysate containing a recombinant GST fusion protein was combined with affinity beads (80 μL bed volume) and binding buffer [10 mM HEPES-Na (pH 7.5), 3.7 mM EDTA, 0.4 M NaCl, and 0.005% Tween 20] in a total reaction volume of 880 μL. The mixture was gently rotated at 4 °C for 1 h. After removal of the supernatant, the beads were washed three times with PBS. Proteins retained on the beads were eluted with 100 μL of 2×SDS-PAGE sample buffer, separated by 10% SDS-PAGE under non-reducing conditions, and visualized by silver staining. Each lysate sample was loaded at 10% of the lysate-equivalent amount represented by the corresponding pull-down sample. Because DreHSP47-1b, DreHSP47-2, PmaHSP47, and Cin-spn10B were expressed at lower levels in *E. coli* than the other proteins, the corresponding samples were loaded at 10 times the amount used for the other samples in SDS-PAGE analysis.

### Y2H-based binding assay

Y2H Gold and Y187 yeast strains were used to express GAL4-BD and GAL4-AD fusion proteins, respectively (TaKaRa Bio, Shiga, Japan). Vertebrate HSP47s, invertebrate HSP47 candidates, PEDF, the integrin α1I and α2I domains, the vWF A3 domain, and Bcl-xL (negative control) were expressed as GAL4-BD fusion proteins. CMPs and Bax (negative control) were expressed as GAL4-AD fusion proteins. Protein–protein interactions were evaluated using the Y2H system as previously described [38]. Briefly, yeast cells expressing GAL4-BD and GAL4-AD fusion proteins were cultured on SD/−Trp and SD/−Leu media, respectively. The two strains were mated in the indicated combinations on yeast peptone dextrose adenine plates, and diploid cells were selected on SD/−Trp/−Leu plates. The selected cells were subsequently cultured at 16, 23, or 30 °C on SD/−Trp/−Leu/−His/−Ade plates supplemented with 200 ng/mL aureobasidin A and 60 μg/mL X-α-Gal to evaluate protein–protein interactions.

### Expression and purification of GST–serpins

*E. coli* strain Rosetta2 harboring GST–serpin expression plasmids was cultured in lysogeny broth containing 100 μg/mL ampicillin. During logarithmic growth, protein expression was induced by adding isopropyl β-D-1-thiogalactopyranoside to a final concentration of 1 mM, followed by incubation at 37 °C for 4 h. Cells were collected by centrifugation and lysed at 4 °C in lysis buffer [50 mM Tris-HCl (pH 8.0), 150 mM NaCl, 5 mM EDTA, and 30% (v/v) glycerol] containing 1 mg/mL lysozyme (FUJIFILM Wako Pure Chemical, Osaka, Japan). A protease inhibitor cocktail and 0.2% Nonidet P-40 Alternative (EMD Millipore, Burlington, MA, USA) were added, and the suspensions were sonicated. Cell debris was removed by centrifugation, and the lysates were mixed with GST–accept resin (Nacalai Tesque, Kyoto, Japan) and incubated at 4 °C for 1 h. The beads were washed with high-ionic-strength buffer (PBS containing 0.4 M NaCl), and bound GST–serpins were eluted with elution buffer [10 mM reduced glutathione and 50 mM Tris-HCl (pH 8.0)]. Fractions containing GST–serpins were buffer-exchanged into 50 mM Tris-HCl (pH 7.6) by dialysis or ultrafiltration using Amicon Ultra centrifugal filters (30-kDa MWCO; Merck, Darmstadt, Germany). Protein purity was assessed by SDS-PAGE followed by Coomassie Brilliant Blue (CBB) staining (Fig. S3). Purified GST–serpins were used within 24 h.

### Protease inhibition assay

Bovine pancreatic trypsin (FUJIFILM Wako Pure Chemical) was mixed with purified GST–serpins at various concentrations in 50 mM Tris-HCl (pH 7.5) containing 1 mM CaCl_2_ and incubated at 25 °C for 1 h. The fluorogenic peptide substrate pERTKR-MCA (Peptide Institute, Osaka, Japan) was then added, and fluorescence was measured at 5-min intervals using a Synergy H1 microplate reader (BioTek Instruments, Winooski, VT, USA) with excitation and emission wavelengths of 360 and 444 nm, respectively. The final concentrations of trypsin, substrate, and GST–serpin were 2 nM, 10 μM, and 0–32 nM, respectively.

### Morpholino oligonucleotide-mediated gene knockdown and morphological imaging

Morpholino-mediated knockdown was performed essentially as described previously [55, 56]. Control MO and *Cin-spn10* ATG MO were microinjected at a concentration of 1 mM into dechorionated, unfertilized wild-type *Ciona* eggs. The MO sequences were as follows: control MO, 5′-cctcttacctcagttacaatttata-3′; *Cin-spn10* ATG MO, 5′-catataagaactgcatgttgaacgg-3′. After MO injection, the eggs were fertilized with sperm from the *Ci-Bra*>GFP transgenic line [57] to visualize notochord cells. Early development was checked approximately 2 h after fertilization, and no obvious abnormalities in early cleavage were observed under the injection conditions used in this study. Embryos were cultured until the mid-tailbud II stage [58] and observed by confocal microscopy. Phenotypic frequencies were calculated by pooling embryos scored in three independent MO injection experiments using different batches of embryos.

### Expression analysis using published single-cell RNA-seq data

Published single-cell RNA-seq data from *Ciona* embryos were used to examine the expression patterns of *Cin-spn10* and collagen genes. The dataset was obtained from GEO under accession number GSE131155 [44]. Cell cluster, tissue, and developmental stage annotations provided in the original dataset were used without re-annotation. For each gene, mean expression values were extracted by tissue class and, within notochord cells, by developmental stage and visualized as heat maps. *Ciona* collagen genes were selected from a previously curated collagen gene list [59].

## Author Contributions

KKF and TK conceived and supervised the study; HI, KKF and TK designed experiments; HI and KKF performed experiments; HI analyzed data; TK and YS provided essential materials; KKF acquired funding; HI wrote the manuscript; all authors made manuscript revisions.

## Acknowledgements

This work was supported by Waseda University Grants for Special Research Projects (Project numbers: 2021C-211, 2023C-156, 2023R-024, and 2024R-027). The authors used ChatGPT (OpenAI) to assist with the development and debugging of scripts used for sequence analysis. The authors reviewed and edited the AI-generated output and take full responsibility for the content of the publication.

## Abbreviations

AD: activation domain
BD: DNA-binding domain
CMP: collagen-mimetic peptide
ER: endoplasmic reticulum
GST: glutathione *S*-transferase
HSP47: heat-shock protein 47
MO: morpholino oligonucleotide
PEDF: pigment epithelium-derived factor
RCL: reactive center loop
vWF: von Willebrand factor
Y2H: yeast two-hybrid

