## Supporting Information for "The emergence of procollagen-specific molecular chaperone HSP47 during animal evolution"

**Table S1. List of vertebrate HSP47s and invertebrate HSP47 candidates**

| Organism | Protein | Accession |
| --- | --- | --- |
| *Homo sapiens* | HsaHSP47 | NP_001193943 |
| *Mus musculus* | MmuHSP47 | NP_001104513 |
| *Gallus gallus* | GgaHSP47 | NP_001383901 |
| *Xenopus laevis* | XlaHSP47 | NP_001080259 |
| *Danio rerio* | DreHSP47-1a | NP_001103844 |
| | DreHSP47-1b | NP_001296752 |
| | DreHSP47-2 | NP_001017564 |
| *Petromyzon marinus* | PmaHSP47 | XP_032831099 |
| *Ciona intestinalis* | Cin-spn10B | XP_009859361 |
| *Branchiostoma floridae* | Bfl-spn1 | XP_035693188 |
| *Strongylocentrotus purpuratus* | Spu-spn1 | XP_030838143 |
| *Drosophila melanogaster* | Dme-spn42Da | NP_524955 |
| *Nematostella vectensis* | Nve-spn1 | XP_001627732 |

**Table S2. Collagen-binding proteins and their identified binding sequences in human collagens**

| Protein | Collagen-binding domain | Binding sequence[a, b] | xGxxGxxGx | Ref |
| --- | --- | --- | --- | --- |
| PEDF | single-domain protein | KGHRGFSGL [a1(I)(87–95)/a1(I)(930–938)] | KGHRGFSGL | 1 |
| integrin α1β1 | αI domain | GLOGEN [a1(II)(121–126)][c] | PGLPGENGP | 2 |
| integrin α2β1 | αI domain | GFOGER [a1(I)(502–507)/a1(III)(322–327)][c] | PGFPGERGP | 3 |
| vWF | A3 domain | RGQOGVMGF [a1(III)(405–413)] | RGQPGVMGF | 4 |

[a] Text in square brackets indicates the positions in collagen

[b] O denotes 4-hydroxyproline

[c] The most potent sequence in collagen

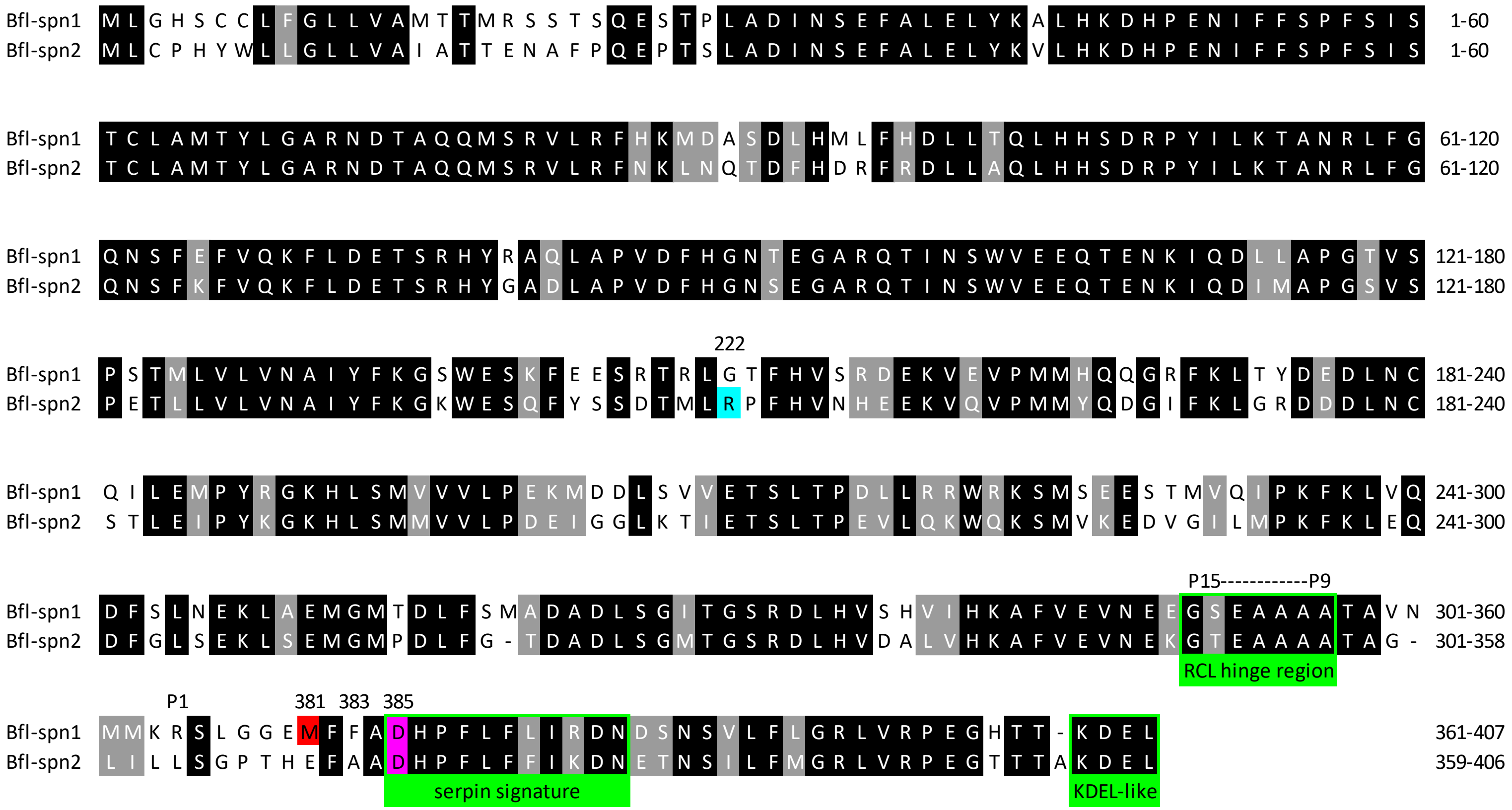


Figure S1. Amino acid sequence alignment of Bfl-spn1 and Bfl-spn2. The alignment was generated from full-length amino acid sequences using ClustalX 2.1. Identical residues are displayed against a black background, whereas conservative substitutions are shaded gray. Residue numbers are shown on the right. The RCL hinge region, the 11-residue serpin signature motif, and the C-terminal ER retrieval signal are enclosed in green boxes with solid outlines and labeled below the alignment. Residues at positions corresponding to HsaHSP47 R222 and D385 are highlighted in cyan and magenta, respectively. Aliphatic residues aligned at the position corresponding to HsaHSP47 L381 are highlighted in red.

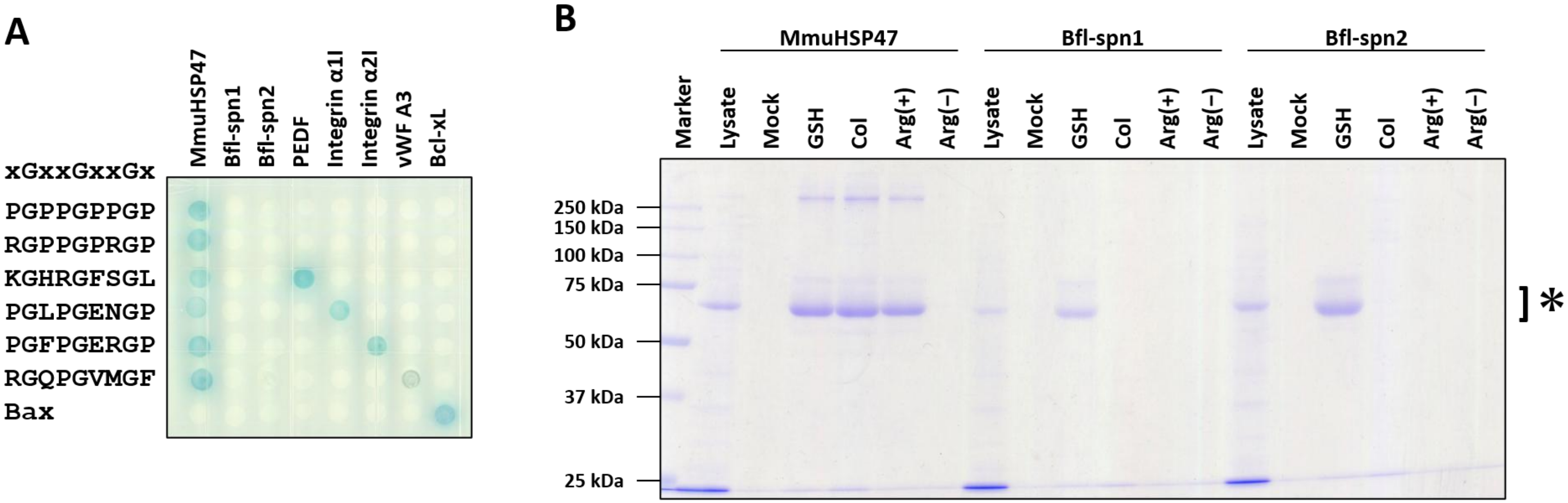



Figure S2. Binding analysis of Bfl-spn1 and Bfl-spn2. (A) Y2H-based binding assay using BD-fused proteins and AD-fused CMPs. Growth of blue colonies indicates an interaction between the corresponding BD and AD fusions. Following mating, yeast cells were cultured at 16 °C for 4 days. (B) Affinity bead-based pull-down assay. Each lysate sample was loaded at 10% of the lysate-equivalent amount represented by the corresponding pull-down sample loaded on the gel. Beads: Mock, no immobilized ligand; GSH, glutathione; Col, bovine dermal type I collagen; Arg(+) and Arg(−), CMPs with and without Arg at the Yaa position, respectively. Proteins were analyzed by SDS-PAGE under non-reducing conditions and visualized by CBB staining. GST–serpins are indicated by the bracket and asterisk.

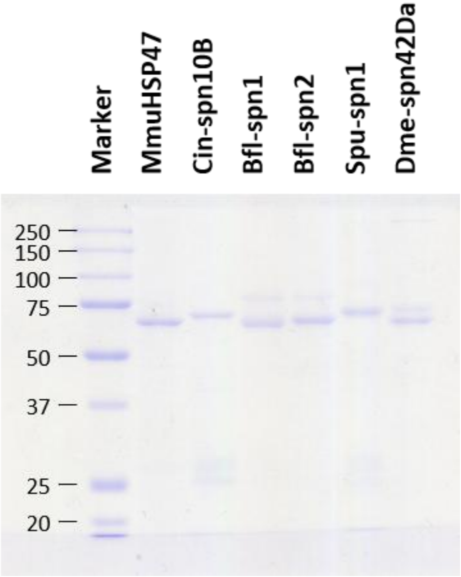



Figure S3. Analysis of purified GST–serpins by 10% SDS-PAGE under non-reducing conditions. Proteins were visualized by CBB staining.

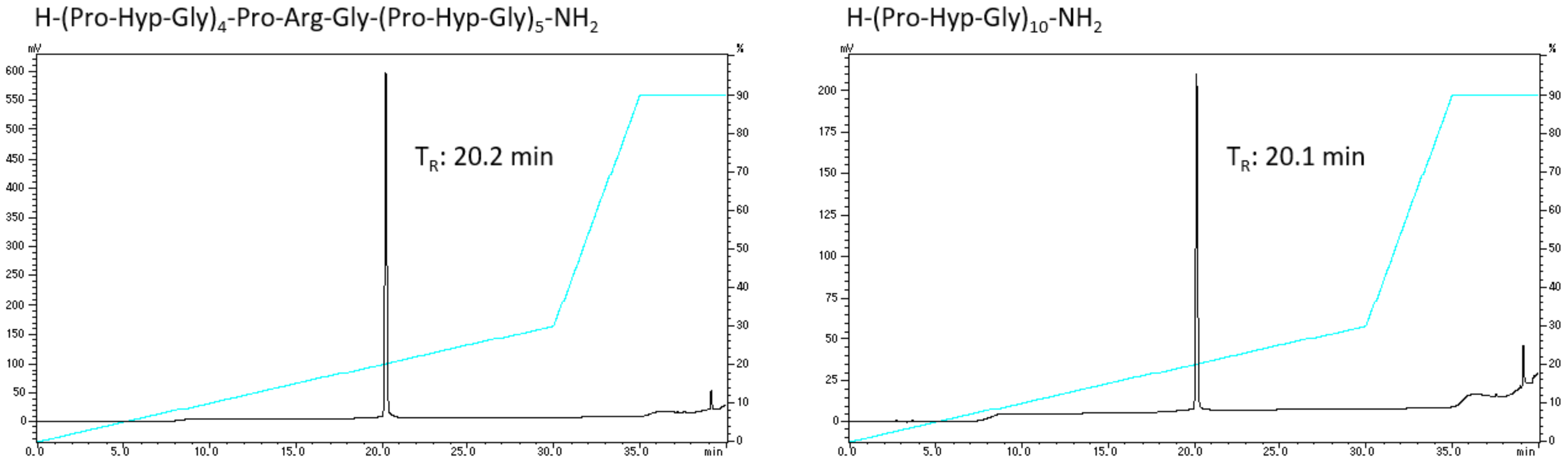


Figure S4. RP-HPLC analysis of peptides. Column, COSMOSIL $5C_{18}$-AR-II (4.6 mm i.d. × 250 mm); elution, linear acetonitrile gradients from 0 to 30% (0–30 min) and from 30 to 90% (30–35 min), followed by a hold at 90% (35–40 min), with 0.05% TFA in both solvents; flow rate, 1 mL $min^{-1}$; detection, 220 nm.

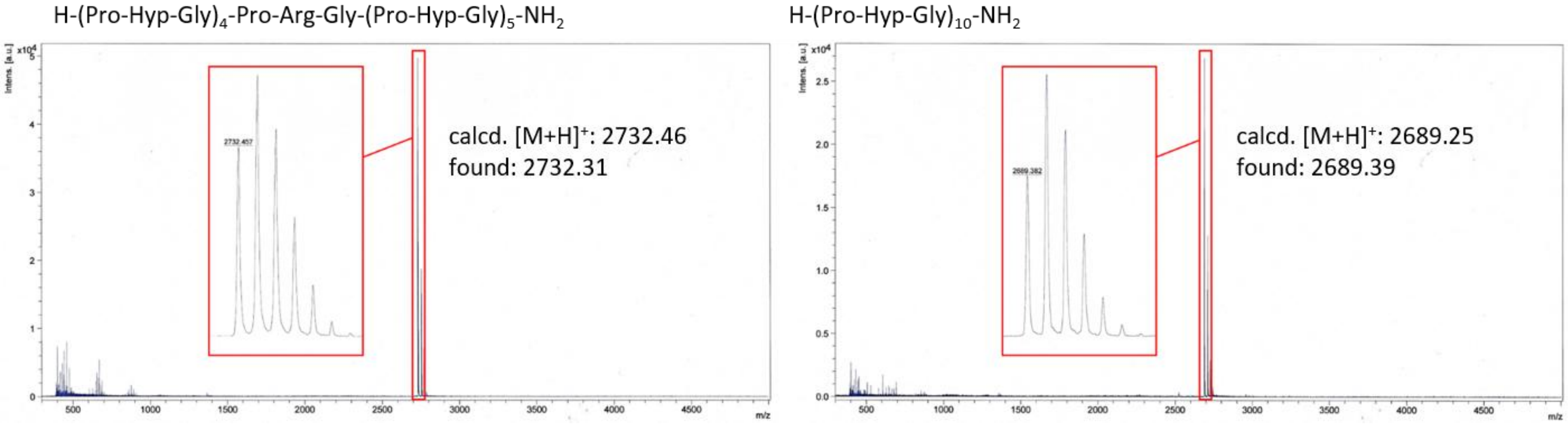


Figure S5. MALDI-TOF MS analysis of the synthetic peptides. Insets show expanded views of the molecular ion peaks.

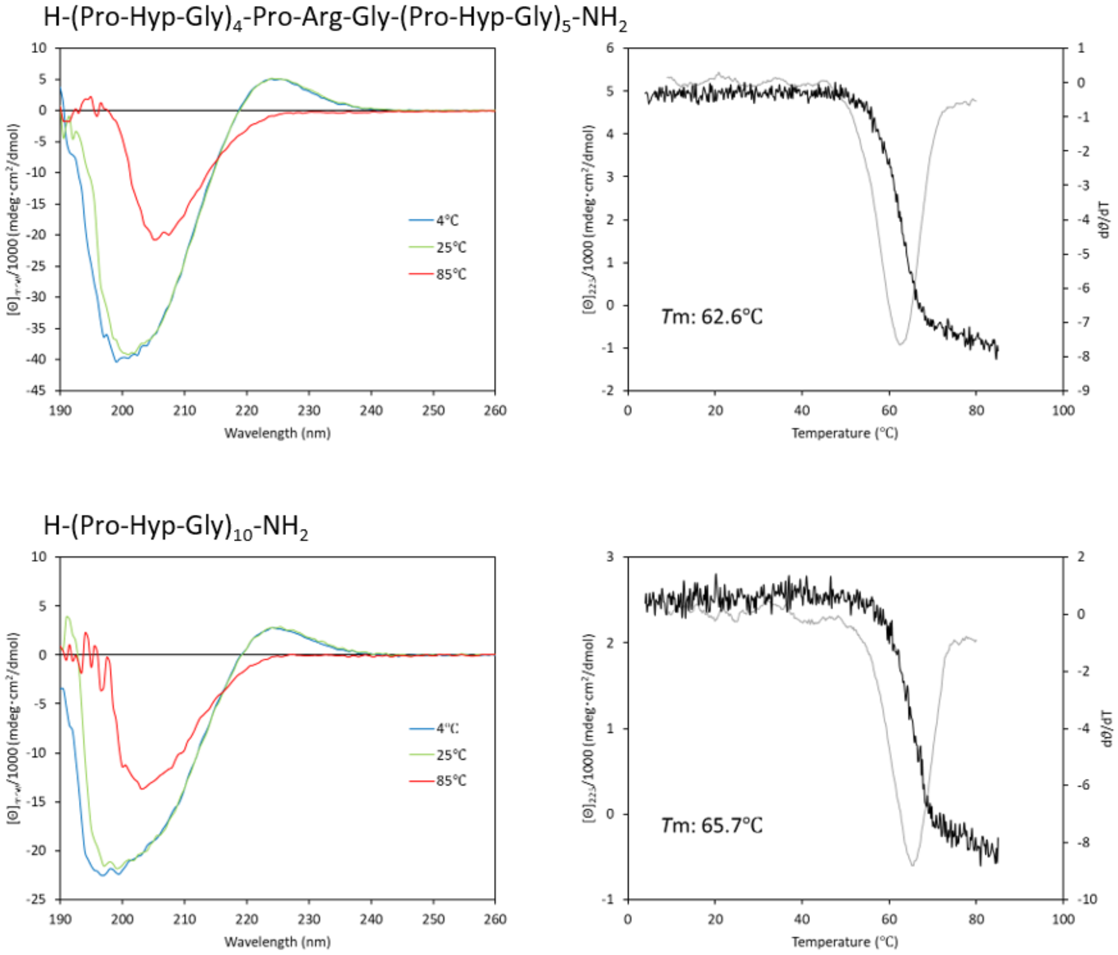


Figure S6. Circular dichroism spectra and thermal melting curves of the synthetic peptides. (Left) CD spectra recorded at 4, 25, and 85°C. (Right) Thermal melting curves of the triple helices (black) and their first derivatives (gray).
